# Enz2Prop: Multitask prediction of enzyme kinetics through residue–atom attention

**DOI:** 10.64898/2026.12.10.772712

**Authors:** Danial Gharaie Amirabadi, Keaun Amani

## Abstract

Choosing an enzyme for a metabolic pathway requires knowing how rapidly it can convert the intended substrate at the concentration available. An enzyme that turns over a substrate fastest at saturation can lose that advantage when substrate is scarce. Kinetic assays can distinguish these cases, but testing every candidate enzyme against each substrate is rarely practical. Here we present Enz2Prop, a multitask model that predicts the Michaelis constant (*K*_*m*_), turnover number (*k*_cat_), and catalytic efficiency (*k*_cat_*/K*_*m*_) from an enzyme sequence and a substrate structure. Enz2Prop learns which residues to emphasize for a given substrate and which atoms to emphasize for a given enzyme. We compared Enz2Prop with five published methods retrained on a common split of 37,255 enzyme–substrate pairs from CatLog. Enz2Prop had lower mean absolute error than each published baseline on matched random-test pairs. Across all labeled test pairs for each endpoint, its errors were 0.456 for *K*_*m*_, 0.507 for turnover, and 0.682 for efficiency in log_10_ units. On held-out enzyme clusters, Enz2Prop ranked first among the benchmarked methods for turnover and efficiency at all four sequence-identity thresholds, although both errors exceeded one log_10_ unit at 40% identity. The *K*_*m*_ ranking varied by threshold. Replacing learned attention with uniform weights increased error for all three parameters. Compared with training each endpoint independently, joint training gave slightly lower random-test error for turnover and efficiency and slightly higher error for *K*_*m*_.

**Graphical abstract:** 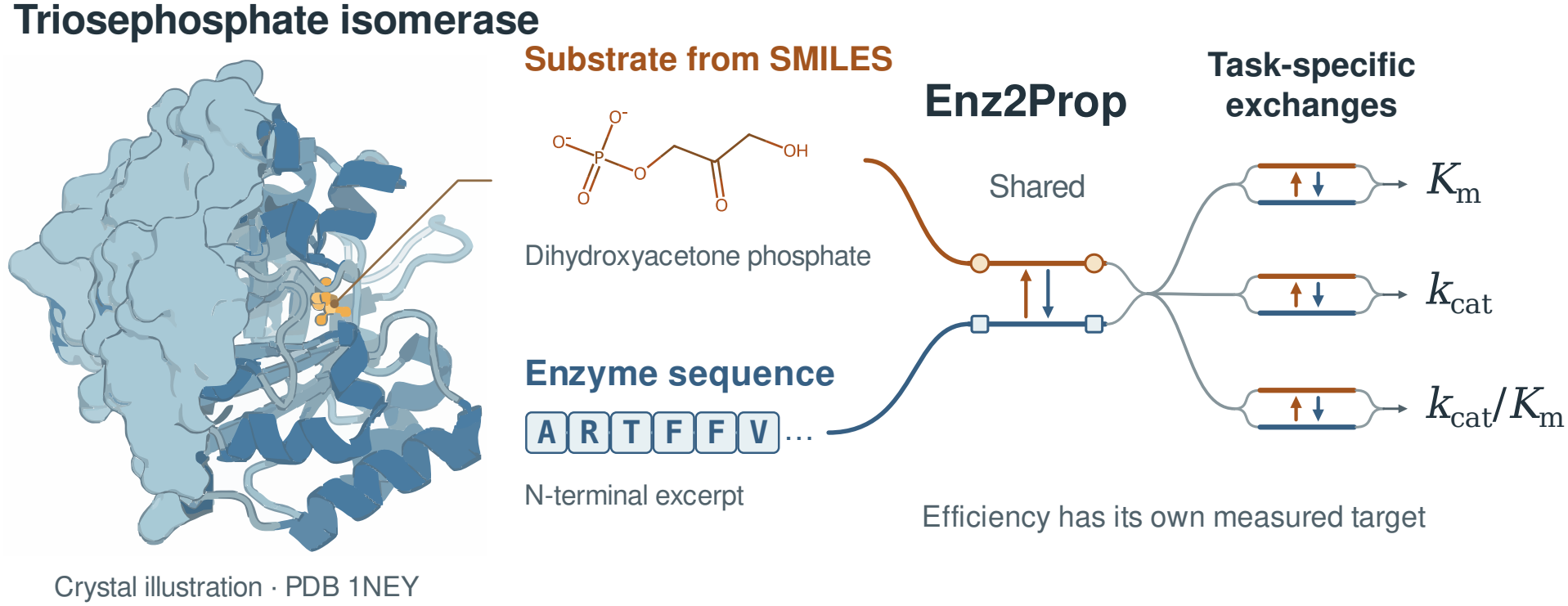

The crystal structure (PDB 1NEY) illustrates the enzyme–substrate pair (Jogl et al., 2003).

## 1 Introduction

How quickly an enzyme converts a substrate depends on both the identity of the substrate and its concentration. Under Michaelis–Menten kinetics, the turnover number (*k*_cat_) gives the rate per active site at substrate saturation. At low concentrations, the rate per active site is approximately proportional to substrate concentration, with catalytic efficiency (*k*_cat_*/K*_*m*_) as the proportionality constant. The Michaelis constant (*K*_*m*_) gives the substrate concentration at half the maximal rate. Estimates of these quantities can help select enzymes for experimental characterization and supply missing parameters for metabolic models (Li et al., 2022; Boorla and Maranas, 2025).

Sequence- and substrate-based predictors offer a way to estimate kinetic parameters for pairs that have yet to be assayed. DLKcat used enzyme sequences and substrate structures to predict turnover (Li et al., 2022). UniKP and CataPro extended this approach to all three kinetic quantities using pretrained representations (Yu et al., 2023; Wang et al., 2025). If a model pools residue features before it sees the substrate, the contribution of each residue to that pooled vector is the same for every substrate of the enzyme. KineCouple addressed this issue by using a substrate representation to weight individual residues in separate models for turnover and *K*_*m*_ (Kang et al., 2026). Here we ask whether residues and atoms can inform one another in both directions, and which parts of that interaction the three kinetic targets can share when only a subset has been measured.

In Enz2Prop, residues and substrate atoms first attend to one another in a block that learns from all three kinetic targets. A second block learns a distinct weighting for each endpoint. A pair measured only for *K*_*m*_ can therefore inform the shared interaction, while the efficiency branch learns from directly reported *k*_cat_*/K*_*m*_ values. We tested the contribution of learned weighting, endpoint specialization, and encoder choice by varying each in turn on the same data splits.

We evaluated Enz2Prop on enzyme–substrate pairs curated from CatLog (Chowdhury Lab, 2026), comparing it with five published methods retrained on the same partition. A random pair holdout can include enzymes seen in training with other substrates. To examine transfer to unfamiliar enzymes, we also evaluated test pairs whose enzyme sequence cluster was absent from both training and validation, following the emphasis on sequence dissimilarity in CatPred (Boorla and Maranas, 2025). We examined how the resulting rankings depend on the kinetic target, enzyme similarity, and the design of the interaction network.

## 2 Data and evaluation

### 2.1 CatLog measurements and kinetic targets

We selected 104,347 records marked verified or corrected in the 30 October 2026 CatLog release (Chowdhury Lab, 2026; Sajeevan et al., 2026). We screened each source record before pooling measurements. We excluded 57 records with restricted measurement sources or terms, two without an explicit measurement license, and 8,507 whose measurements were available under CC BY 4.0 but whose supplied substrate structure or enzyme sequence carried a provenance restriction. One further record reported only *K*_*i*_. This left 95,780 records. Eligible records for the same enzyme–substrate pair could still contribute measurements.

We required a resolved sequence for the assayed enzyme, a substrate structure with fully specified atoms that RDKit could parse, and at least one positive, finite kinetic measurement in convertible units. We expressed *K*_*m*_ in mM, *k*_cat_ in s^*−*1^, and catalytic efficiency in mM^*−*1^ s^*−*1^. We preserved charge, stereochemistry, and disconnected components when canonicalizing substrates. Of 51,779 records meeting these criteria, 73 exceeded the sequence length limit of 2,046 residues.

For wild-type enzymes, we required the sequence to match the reported parent or an exact contiguous fragment. For variants, the annotated substitutions had to reproduce the assayed sequence, allowing a single verified residue-number offset. We withheld measurements with ambiguous enzyme assignments, unresolved units, conflicting values, or limits reported as inequalities. When a concern affected only one endpoint, we retained the record’s other eligible measurements. In total, 48,082 records contributed to the targets (Table S1).

We pooled measurements across reported assay conditions when records had identical enzyme sequences and identical canonical isomeric substrate SMILES. Following Boorla and Maranas (2025), we used the maximum reported *k*_cat_ and the geometric mean of reported *K*_*m*_ values for each pair. For catalytic efficiency, we took the geometric mean of directly reported *k*_cat_*/K*_*m*_ values. Because each endpoint draws on its own measurements, this efficiency target can differ from the ratio of the aggregated *k*_cat_ and *K*_*m*_ values. We modeled all three targets on the log_10_ scale and masked missing endpoints. The resulting 37,255 distinct pairs contained 14,484 enzyme sequences and 5,888 substrates. All three endpoints were observed for 23,312 pairs, two for 5,758, and one for 8,185.

### 2.2 Data splits and sequence-identity cohorts

We kept each pair’s measurements together and used seed 0 for both shuffles. We held out 10% of pairs for testing and 10% of the remainder for validation (Table S2). Each kinetic target had a similar distribution across the three partitions (Figure 1).

**Figure 1:**
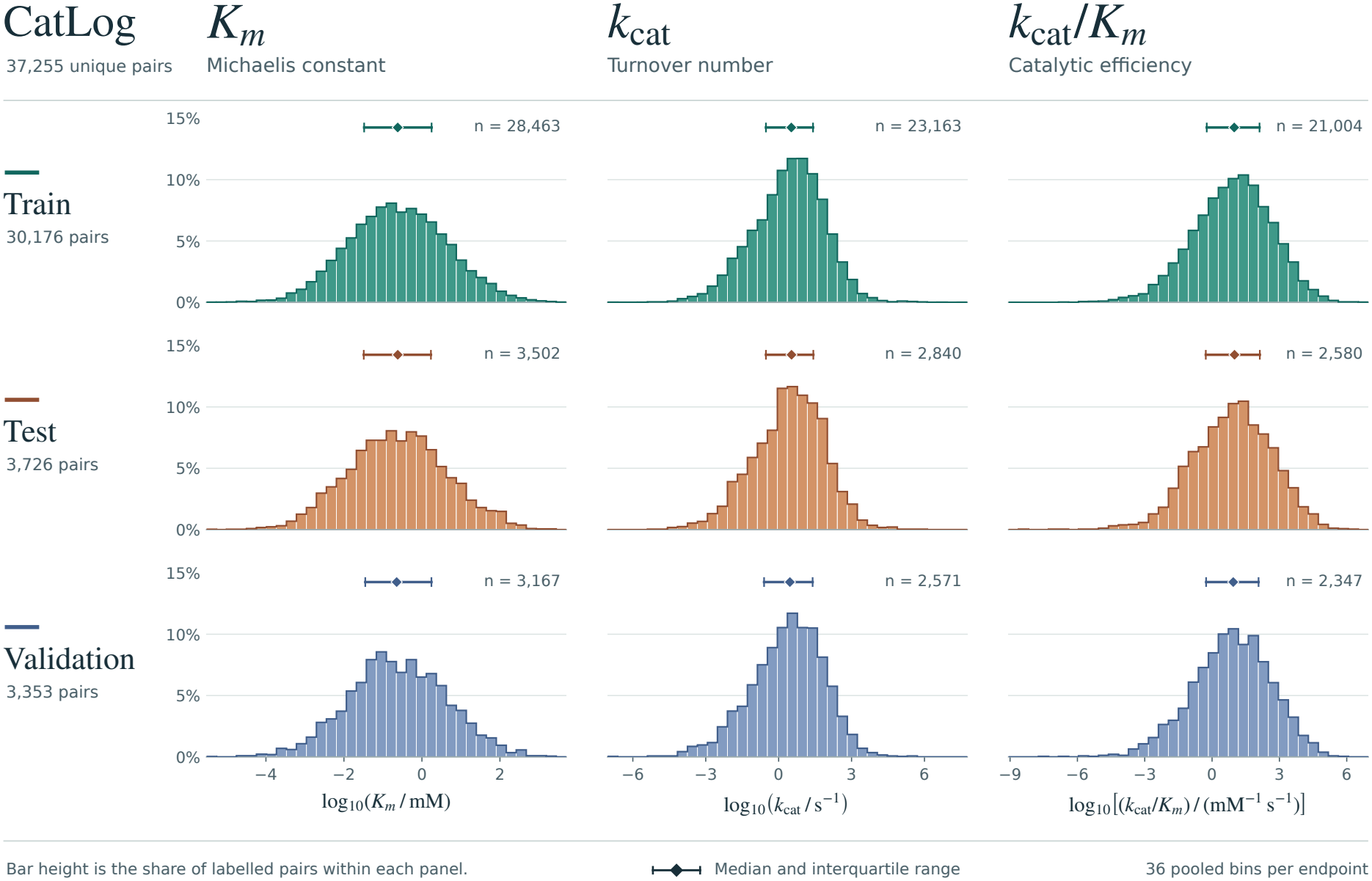
Measured kinetic targets by partition. Bars show within-panel percentages in 36 equal-width bins spanning each endpoint’s pooled log_10_ values. Diamonds and whiskers mark medians and interquartile ranges.

In each partition, median catalytic efficiency was close to 10 mM^*−*1^ s^*−*1^, and the 75th percentile was more than 200 times the 25th percentile. The random test covered this broad kinetic range largely through new combinations of familiar partners. In 2,673 of its 3,726 pairs, both the enzyme and the substrate had appeared in training with a different partner. Only 37 pairs contained an enzyme and a substrate both absent from training.

To test transfer to less familiar enzymes, we used MMseqs2 `easy-cluster` (Steinegger and Söding, 2017) to define four out-of-distribution (OOD) cohorts within the random test. We clustered the full CatLog sequence catalog independently at minimum sequence identities of 40%, 60%, 80%, and 99%, then mapped each retained sequence to its cluster at each threshold. A test pair qualified when its enzyme’s cluster contained no enzyme from training or validation, across any endpoint. These cohorts can overlap because the sequences were clustered independently at each threshold.

### 2.3 Baseline methods and evaluation metrics

We trained five published baselines on the CatLog training partition using the authors’ code. We evaluated ten-member CatPred and OmniESI ensembles on *K*_*m*_ and *k*_cat_ (Boorla and Maranas, 2025; Nie et al., 2025). We evaluated a ten-member CataPro ensemble and one UniKP forest per endpoint on all three targets (Wang et al., 2025; Yu et al., 2023), and a single DLKcat model on *k*_cat_ (Li et al., 2022). For each comparison we scored Enz2Prop and the baseline on the same labeled pairs accepted by both methods.

We also evaluated three simple predictors per endpoint. The first returned the median training target. The second used ridge regression on a positional one-hot encoding of the first 1,023 residues, with one category for each standard amino acid, one for other residues, and zeros beyond the sequence end. The third concatenated the same sequence encoding with a 2,048-bit Morgan substrate fingerprint (radius 2, chirality enabled). We fitted both ridge models on training pairs and selected the penalty from {1, 10, 100, 1000} by validation mean absolute error (MAE) separately for each endpoint and feature set.

On the random test, we report MAE, root mean squared error (RMSE), the coefficient of determination (*R*^2^), and Spearman’s rank correlation (*ρ*) where available. MAE and RMSE are in log_10_ units. For each OOD cohort we report MAE and the number of eligible pairs for that endpoint (Table S3).

## 3 Enz2Prop

Enz2Prop takes an amino acid sequence and a substrate SMILES string as input and predicts *K*_*m*_, *k*_cat_, and catalytic efficiency for that pair (Figure 2).

**Figure 2:**
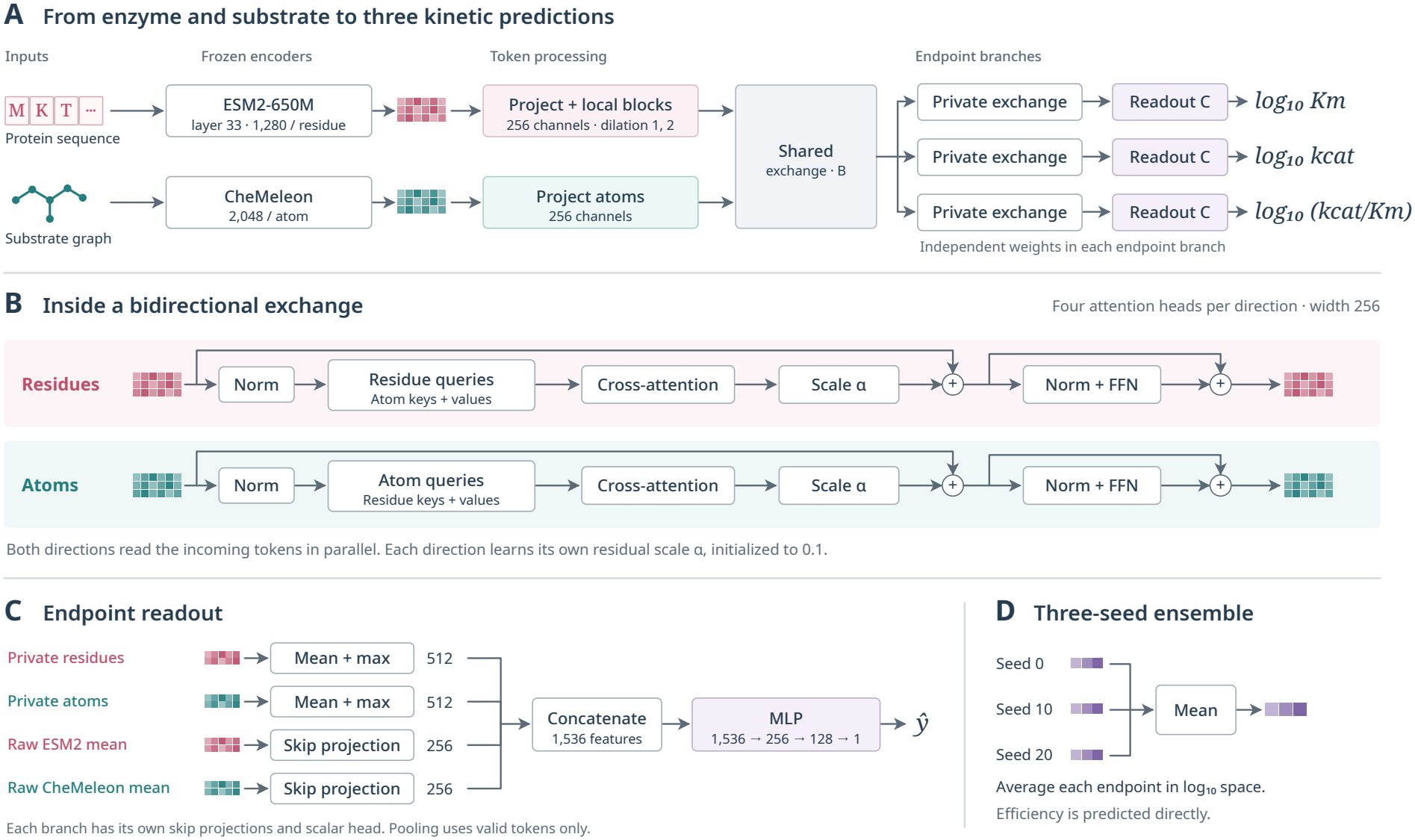
Enz2Prop architecture. (A) Frozen encoders produce one vector per residue and per atom. (B) In each exchange, residues attend to atoms and atoms attend to residues. (C) Each endpoint combines its pooled interaction features with the mean outputs of the frozen encoders. (D) Three independently trained models contribute equally to each prediction.

### 3.1 Protein and substrate representations

We used the 1,280-dimensional residue vectors from layer 33 of ESM2-650M (Lin et al., 2023). Curation admitted sequences of up to 2,046 residues. For sequences longer than 1,023 residues, only the first 1,023 entered the encoder. We parsed the substrate SMILES into a molecular graph and applied the CheMeleon bond message-passing encoder to obtain a 2,048-dimensional representation of each atom (Burns et al., 2026). Both encoders remained frozen during kinetic prediction training. Separate trainable layers normalized and linearly projected the residue and atom vectors to 256 dimensions. Two residual blocks then processed the residue sequence. Each applied a depthwise convolution of width five followed by a feed-forward network, with dilation one in the first block and two in the second. The projected atom vectors entered the shared interaction block directly.

### 3.2 Shared and endpoint-specific interactions

Prot2Prop combined a shared adapter with task-specific adapters to predict six protein properties from a frozen protein representation (Gharaie Amirabadi et al., 2026). Enz2Prop applies this multitask design to enzyme–substrate pairs. All three kinetic targets share an initial interaction between residue and atom features, and each target has its own second interaction block.

In each interaction block, every residue queries the substrate atoms and every atom queries the enzyme residues using four-head scaled dot-product attention. Both directions use the incoming representations, so the two updates happen in parallel. Each direction learns a scalar, initialized to 0.1, that scales its attention update before residual addition. A residual feed-forward network then updates each vector. Padding is masked in attention and pooling.

The first block gives all three tasks the same representation of a pair. Each endpoint applies the second exchange with its own weights and pools the resulting residue and atom vectors separately by their means and elementwise maxima. These four 256-dimensional vectors describe the pair after both exchanges. To retain information from before the exchanges, each branch also projects the mean residue and mean atom vectors from the original encoders to 256 dimensions each. The branch concatenates all six vectors and passes the resulting 1,536 features through hidden layers of widths 256 and 128 to a scalar output. The efficiency branch learns directly from measured *k*_cat_*/K*_*m*_.

### 3.3 Multitask training and ensemble prediction

We standardized each log_10_ target using the mean and population standard deviation of its observed training values. Each pair contributed a smooth L1 loss (*β* = 0.5) only for the endpoints measured for that pair. We weighted each endpoint’s summed loss inversely by its number of observed training labels, giving the three tasks equal weight over an epoch. A pair with only a *K*_*m*_ measurement therefore updated the shared layers and the *K*_*m*_ branch.

We trained one joint model for each of three random seeds (0, 10, and 20) using AdamW in batches of 32 pairs. The learning rate rose from 3*×* 10^*−*5^ to 3 *×* 10^*−*4^ over three epochs, followed by cosine decay. We used dropout of 0.1, weight decay of 10^*−*4^ on weight matrices, and gradient norm clipping at 1. Training ran for up to 80 epochs and stopped after 12 consecutive epochs without improvement. For each seed, we selected one checkpoint for all three endpoints by minimizing their unweighted mean validation MAE in log_10_ units, retaining the earlier epoch in a tie. At inference, we reversed the standardization for each endpoint and averaged the three predictions in log_10_ space.

## 4 Benchmark results

### 4.1 Prediction on the random holdout

Enz2Prop had the lowest random-test MAE in each matched comparison (Table 1). For *K*_*m*_, the ranking depended on the metric. Enz2Prop had a lower MAE than UniKP (0.456 versus 0.463), while UniKP had a lower RMSE (0.636 versus 0.647) and a higher *R*^2^ (0.745 versus 0.736). For *k*_cat_, Enz2Prop achieved an MAE of 0.507, followed by UniKP and OmniESI, both at 0.528.

**Table 1:** Random-test scores on matched enzyme–substrate pairs. MAE and RMSE are in log_10_ units. The multiplier gives the number of fitted members. Separate Enz2Prop rows give the reference scores on CatPred’s eligible pairs.

| Model | Pairs | MAE | RMSE | *R*<sup>2</sup> | Spearman's *ρ* |
|---|---|---|---|---|---|
| *K<sub>m</sub>* |  |  |  |  |  |
| Enz2Prop ×3 | 3,502 | 0.456 | 0.647 | 0.736 | 0.863 |
| UniKP ×1 | 3,502 | 0.463 | 0.636 | 0.745 | 0.864 |
| CataPro ×10 | 3,502 | 0.659 | 0.837 | 0.558 | 0.748 |
| OmniESI ×10 | 3,502 | 0.472 | 0.646 | 0.737 | 0.856 |
| Enz2Prop ×3 (CatPred rows) | 3,499 | 0.455 | 0.646 | 0.737 | 0.863 |
| CatPred ×10 | 3,499 | 0.493 | 0.679 | 0.710 | 0.840 |
| *k*<sub>cat</sub> |  |  |  |  |  |
| Enz2Prop ×3 | 2,840 | 0.507 | 0.756 | 0.733 | 0.855 |
| UniKP ×1 | 2,840 | 0.528 | 0.772 | 0.721 | 0.842 |
| CataPro ×10 | 2,840 | 0.862 | 1.124 | 0.409 | 0.654 |
| DLKcat ×1 | 2,840 | 0.960 | 1.261 | 0.257 | 0.496 |
| OmniESI ×10 | 2,840 | 0.528 | 0.756 | 0.733 | 0.848 |
| Enz2Prop ×3 (CatPred rows) | 2,837 | 0.507 | 0.756 | 0.732 | 0.855 |
| CatPred ×10 | 2,837 | 0.613 | 0.862 | 0.652 | 0.794 |
| *Measured k*<sub>cat</sub>/*K<sub>m</sub>* |  |  |  |  |  |
| Enz2Prop ×3 | 2,580 | 0.682 | 0.973 | 0.696 | 0.831 |
| UniKP ×1 | 2,580 | 0.743 | 1.029 | 0.661 | 0.806 |
| CataPro ×10 | 2,580 | 1.131 | 1.429 | 0.346 | 0.611 |

On the 2,580 pairs with measured catalytic efficiency, Enz2Prop had the lowest MAE (0.682 in log_10_ units) and the highest Spearman correlation (*ρ* = 0.831). UniKP ranked second on both metrics.

CatPred accepted three fewer pairs for both *K*_*m*_ and turnover. On its eligible pairs, MAE was 0.493 for *K*_*m*_ and 0.613 for turnover, compared with 0.455 and 0.507 for Enz2Prop.

Among the simpler controls, a positional encoding of the enzyme sequence improved on the training median for all three endpoints. Adding a substrate fingerprint reduced MAE most for *K*_*m*_, from 0.695 to 0.607 on the same 3,502 random-test pairs (Table S4).

Across the broad range of catalytic efficiencies in the random test (Figure 1), Enz2Prop ranked pairs well but predicted a smaller separation between the least and most efficient pairs than the measurements showed (Figure 3).

**Figure 3:**
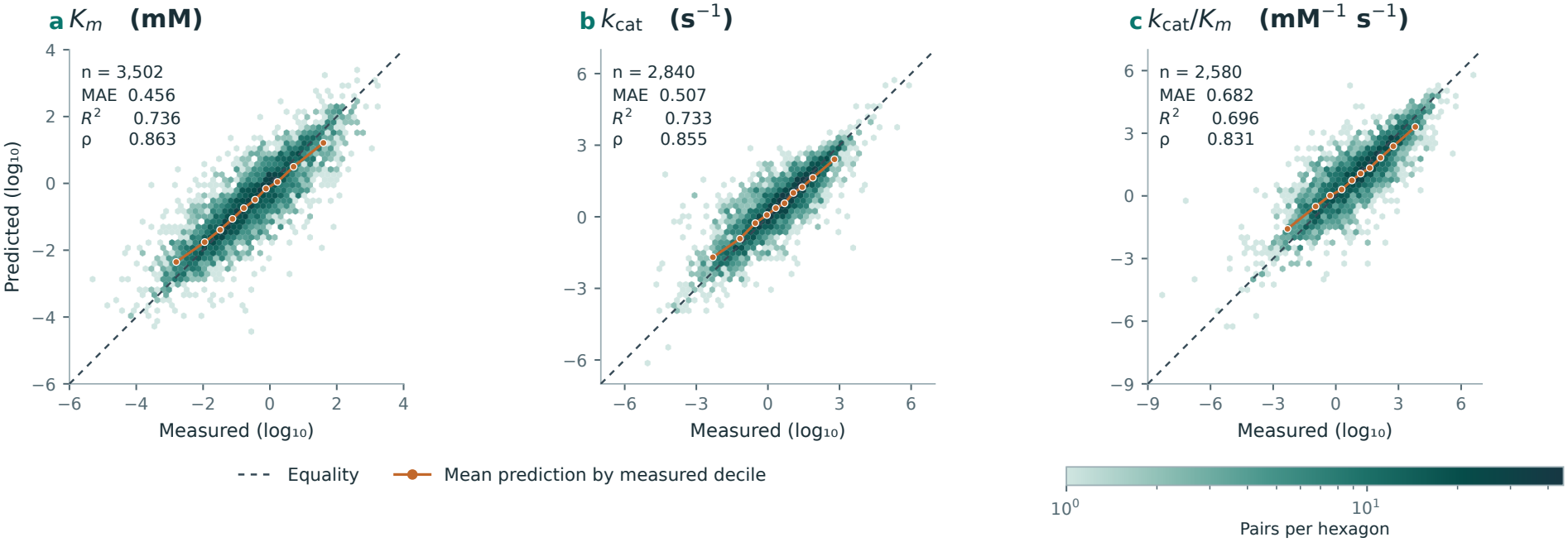
Enz2Prop predictions against measured *K*_*m*_ (a), turnover number (b), and catalytic efficiency (c) on the random test. Hexagon color gives the number of pairs on a common logarithmic count scale. The dashed line marks equality. Each orange point shows the mean measured and predicted log_10_ values for one decile of the measured endpoint.

In the lowest decile of measured efficiency, the geometric mean prediction was 5.4 times the measured geometric mean. In the highest decile, it was about one-third as large. For *K*_*m*_ and turnover, mean predictions on the log_10_ scale likewise exceeded the mean measurement in the lowest decile and fell below it in the highest.

### 4.2 Generalization across sequence-identity cohorts

For enzymes in clusters absent from training and validation, Enz2Prop’s MAE exceeded its full random-test MAE at all four identity thresholds for each endpoint (Figure 4). In OOD40, MAE reached 0.711 for *K*_*m*_, 1.083 for turnover, and 1.087 for measured efficiency.

**Figure 4:**
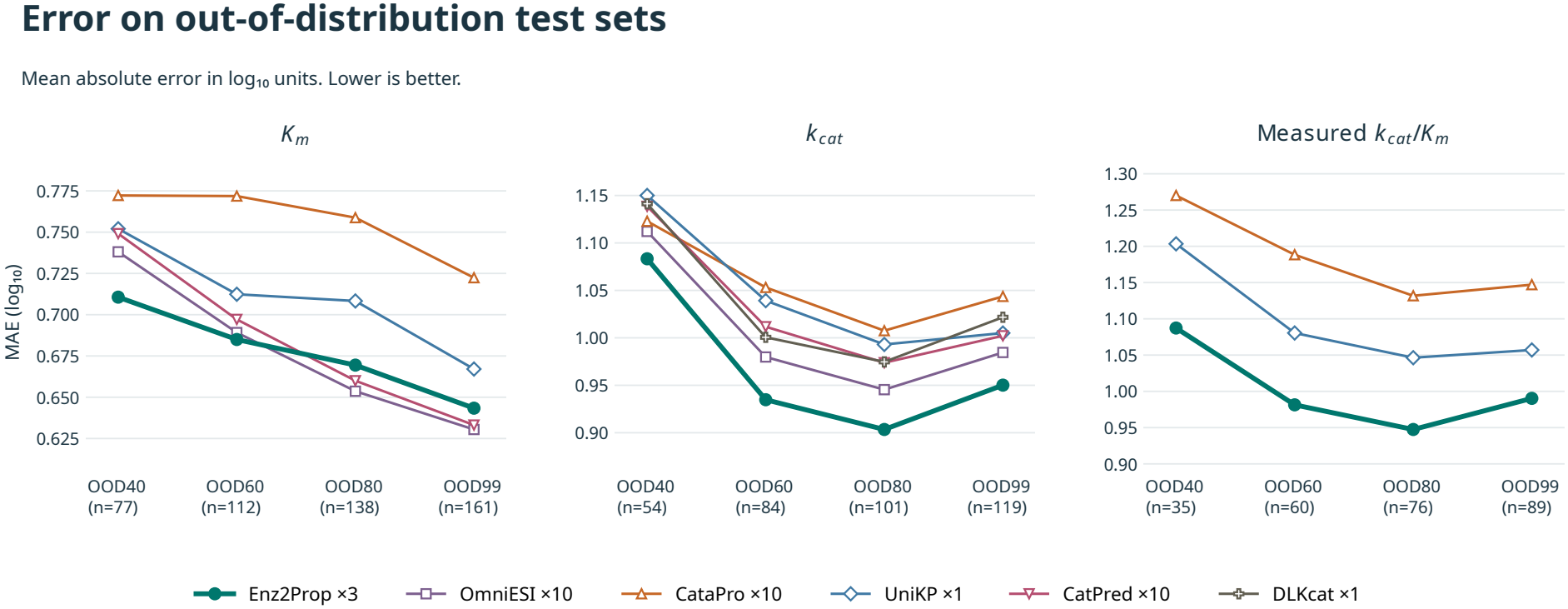
Mean absolute error (log_10_ units) on the four enzyme-cluster holdouts. Within each panel, models are scored on the same labeled pairs at each threshold. Counts below the thresholds give the number of pairs for that endpoint. Lines connect the point estimates for each model.

For *K*_*m*_, the ordering changed with the cohort. Enz2Prop had the lowest MAE on OOD40 and OOD60 (0.711 and 0.685). On OOD80 and OOD99, OmniESI achieved MAEs of 0.654 and 0.630, CatPred achieved 0.660 and 0.633, and Enz2Prop achieved 0.669 and 0.643.

For *k*_cat_, Enz2Prop had the lowest MAE at all four thresholds, followed by OmniESI. For measured efficiency, Enz2Prop also had the lowest MAE in each cohort, followed by UniKP. The efficiency cohorts contained 35 to 89 labeled pairs and overlapped, so these four estimates reflect some of the same measurements.

The two ridge models outperformed the training median on the random test for all three endpoints. On OOD40, the median had lower MAE for all three. Adding the substrate fingerprint to the sequence model gave the largest error on the 35 pairs with measured efficiency (Table S4).

## 5 Ablation studies

### 5.1 Interaction architecture

We varied three features of the interaction network individually, keeping the ESM2-650M and CheMeleon encoders, training recipe, and split fixed. Each comparison used the same seeds (0, 10, and 20) and the same labeled pairs for each endpoint and cohort (Figure 5).

**Figure 5:**
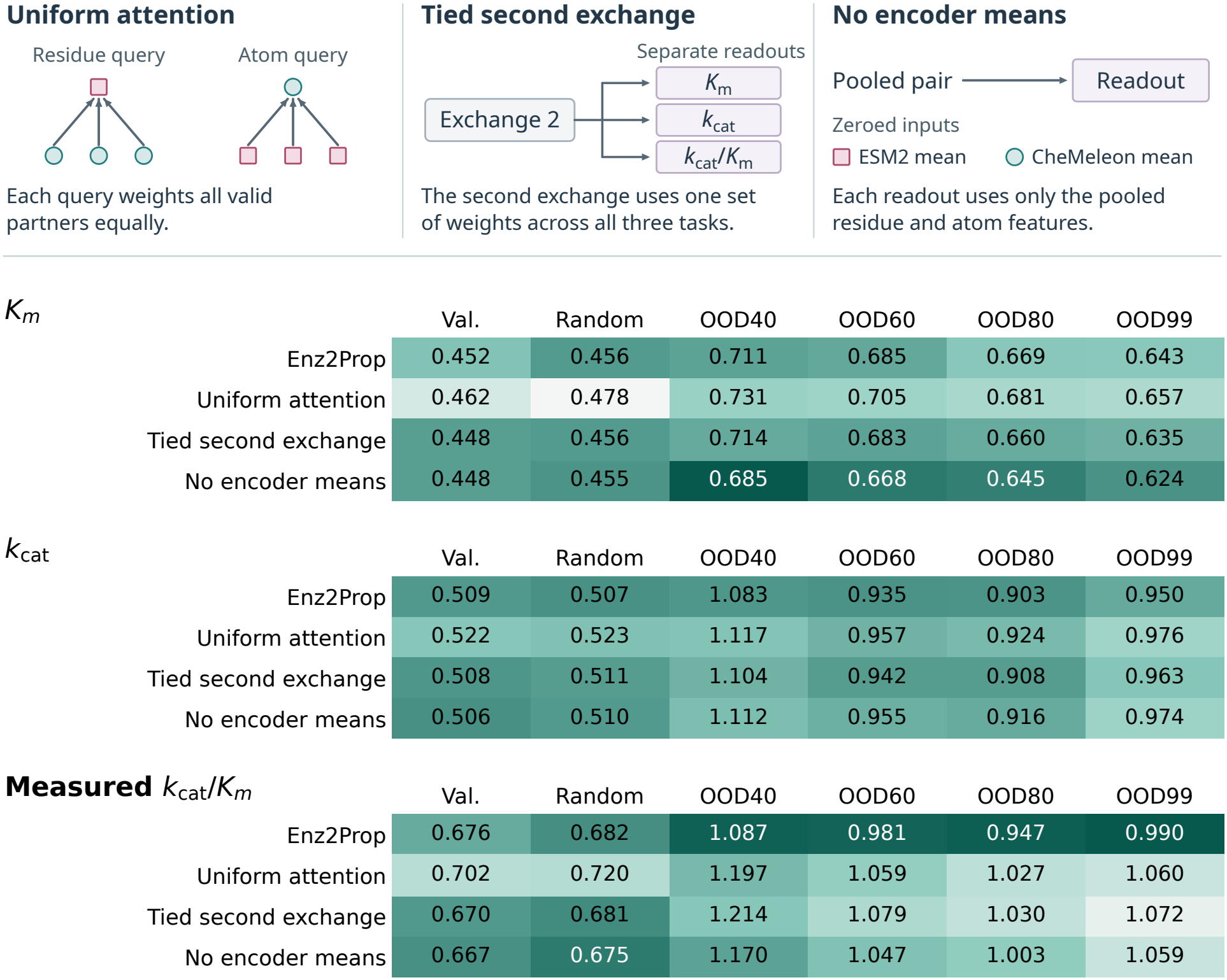
Architecture ablations. The schematics show, from left to right, the three variants listed below Enz2Prop in each heatmap. Cells give MAE in log_10_ units for the three-seed ensembles. Within each endpoint and cohort, darker shading indicates lower MAE. The color range for each column is shared with the corresponding column in Figure 6.

Learned attention weights lowered error for all three endpoints. Giving every valid atom equal weight for each residue query, and every valid residue equal weight for each atom query, increased MAE in all 18 endpoint–cohort comparisons. For measured efficiency, uniform attention gave a random-test MAE of 0.720 and an OOD40 MAE of 1.197. The model with learned weights gave lower errors on both sets (0.682 and 1.087, respectively).

Sharing the second exchange across endpoints had a different effect on the random test and OOD cohorts. With separate readouts retained, the random-test efficiency MAEs were nearly identical (0.681 with shared weights and 0.682 with endpoint-specific weights). The endpoint-specific exchange had lower turnover and efficiency MAE on all four OOD cohorts. On OOD40, efficiency MAE was 1.087 with endpoint-specific weights and 1.214 with shared weights.

Removing the direct connections from the frozen encoders to the readout favored different targets on different splits. Zeroing both projected encoder means lowered *K*_*m*_ MAE in every OOD cohort, including OOD40 (0.685 versus 0.711 with the means present). Retaining those means gave lower turnover and efficiency MAEs in all four cohorts. For efficiency, this ordering reversed on the random test, where removing the direct connections gave a slightly lower MAE (Figure 5).

### 5.2 Joint and single-task training

To test whether joint training helped each endpoint, we also trained three single-task models per endpoint, one for each seed. All models used the same frozen ESM2-650M and CheMeleon features. In the single-task models, each endpoint had its own trainable weights throughout, including both residue–atom interaction blocks. We used the same split and seeds for both approaches. For each seed, we selected each single-task checkpoint by its endpoint’s validation MAE and the joint checkpoint by the mean validation MAE across endpoints.

The single-task *K*_*m*_ model gave lower MAE on validation, on the random test, and in all four enzyme-cluster holdouts (Table 2). Joint training gave lower turnover and efficiency MAE on the random test. That ordering also held in three of the four enzyme-cluster holdouts for turnover and in two for efficiency.

**Table 2:** Joint and single-task Enz2Prop ensembles on matched pairs. Each value is the MAE in log_10_ units after averaging predictions from three seeds. Cohort sizes are given in Table S2.

| Endpoint | Training | Validation | Random test | OOD40 | OOD60 | OOD80 | OOD99 |
|---|---|---|---|---|---|---|---|
| *K<sub>m</sub>* | Joint | 0.452 | 0.456 | 0.711 | 0.685 | 0.669 | 0.643 |
|  | Single-task | 0.445 | 0.452 | 0.690 | 0.669 | 0.649 | 0.626 |
| *k*<sub>cat</sub> | Joint | 0.509 | 0.507 | 1.083 | 0.935 | 0.903 | 0.950 |
|  | Single-task | 0.514 | 0.511 | 1.076 | 0.938 | 0.909 | 0.967 |
| *k*<sub>cat</sub>/*K<sub>m</sub>* | Joint | 0.676 | 0.682 | 1.087 | 0.981 | 0.947 | 0.990 |
|  | Single-task | 0.682 | 0.690 | 1.080 | 0.970 | 0.949 | 1.002 |

### 5.3 Encoder choice and protein model size

We crossed three frozen protein encoders with three frozen molecular encoders. The protein encoders were ESM2-650M, ESM Cambrian 600M (ESMC-600M), and ProstT5 in amino-acid-to-fold mode (Lin et al., 2023; EvolutionaryScale, 2024; Heinzinger et al., 2024). The molecular encoders were CheMeleon, KERMT, and Mole-BERT (Burns et al., 2026; Adrian et al., 2025; Xia et al., 2023). Each combination used the same 256-channel interaction architecture and three-seed training recipe (Figure 6).

**Figure 6:**
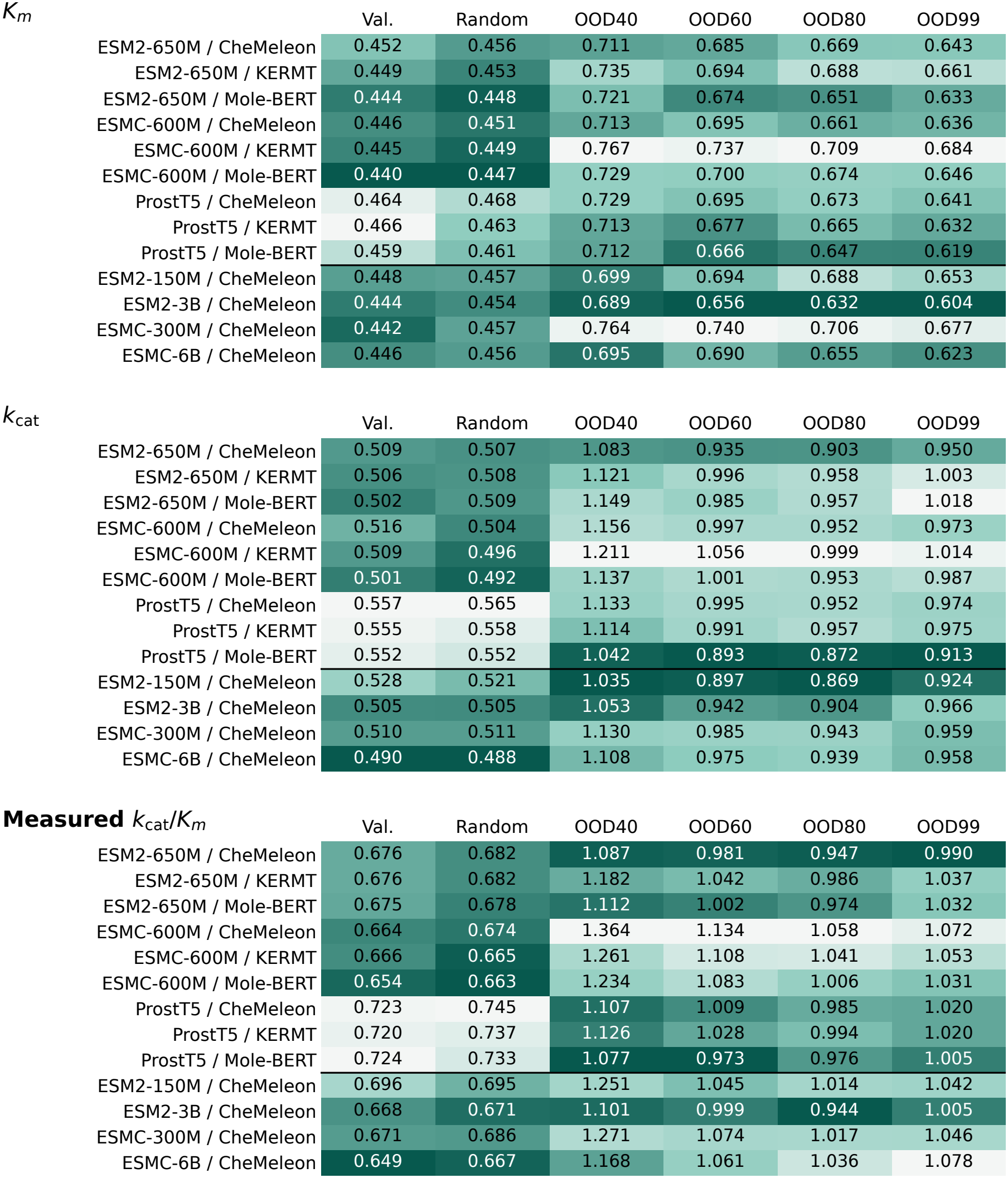
MAE (log_10_ units) for the frozen encoder comparisons. The first nine rows in each panel cross protein and molecular encoders. The four rows below the line vary protein encoder size with CheMeleon fixed. Shading follows Figure 5.

Among the nine combinations, ESM Cambrian 600M with Mole-BERT had the lowest random-test MAE for all three endpoints, with 0.447 for *K*_*m*_, 0.492 for *k*_cat_, and 0.663 for measured efficiency. The ordering changed for enzymes in unfamiliar clusters. On OOD40, this combination had a turnover MAE of 1.137 and an efficiency MAE of 1.234. With ProstT5 and the same Mole-BERT encoder, these values were 1.042 and 1.077, the lowest in the grid for both targets. ProstT5 with Mole-BERT also gave the lowest *K*_*m*_ MAE on OOD60, OOD80, and OOD99. On OOD40, ESM2-650M with CheMeleon and ProstT5 with Mole-BERT had similar *K*_*m*_ MAEs (0.711 and 0.712).

We then held CheMeleon fixed and varied protein encoder size within each family. ESM2-3B gave lower *K*_*m*_ MAE than ESM2-650M on all four OOD cohorts, including OOD40 (0.689 versus 0.711) and OOD99 (0.604 versus 0.643). For turnover, ESM2-150M had the lowest MAE of the three ESM2 sizes on every OOD cohort, although its random-test MAE was the highest (0.521). Within the ESM Cambrian family, the 6B model had the lowest random-test turnover MAE (0.488) and the lowest OOD40 *K*_*m*_ MAE (0.695). The best-performing size therefore depended on both the kinetic target and the evaluation cohort.

## 6 Discussion

Across all three kinetic targets, giving residues and atoms learned weights yielded lower MAE than weighting interaction partners uniformly. This pattern held in all 18 endpoint–cohort comparisons with the same encoder and readout designs (Figure 5). The second interaction block also benefited from task specialization on unfamiliar enzyme clusters. Sharing its weights across endpoints gave nearly identical random-test efficiency MAE, while separate blocks gave lower efficiency and turnover MAE in every enzyme-cluster holdout. These comparisons measure predictive performance. Whether high-weight residue–atom pairs correspond to physical contacts requires an independent structural comparison.

The random holdout and the enzyme-cluster holdouts answer different questions about transfer. In 2,673 of the 3,726 random-test pairs, both partners had appeared in training in other combinations. Enz2Prop had the lowest MAE among the published baselines for each endpoint on this split. When the enzyme belonged to a cluster absent from training and validation, that ranking persisted for turnover and measured efficiency across all four thresholds. For *K*_*m*_, OmniESI and CatPred had lower MAE on OOD80 and OOD99 (Figure 4). Even where Enz2Prop ranked first, errors could be substantial. OOD40 MAE exceeded one log_10_ unit for both turnover and efficiency. The 35 measured efficiencies in OOD40 also limit the precision of that comparison, and overlap among the independently clustered cohorts means that the four thresholds reuse some of the same measurements.

The encoder experiments give a practical reason to specify the intended kinetic endpoint when choosing a model. With CheMeleon fixed, ESM2-3B gave the lowest *K*_*m*_ MAE of the three ESM2 sizes in every enzyme-cluster holdout, whereas ESM2-150M gave the lowest turnover MAE in those same cohorts (Figure 6). Thus even with identical test pairs for a given endpoint and a common training recipe, increasing protein encoder size offered no consistent advantage across targets.

Each prediction inherits the meaning of its training target. For an enzyme–substrate pair assayed under several conditions, the turnover target is the highest reported value, while the *K*_*m*_ and efficiency targets summarize their respective measurements by geometric means. A direct efficiency prediction can therefore draw on evidence from an assay for which individual turnover and *K*_*m*_ values were unavailable. The same sequence and substrate receive the same prediction at every pH and temperature. Predicting how kinetics change between two assay conditions would require retaining those measurements separately and giving the model their conditions as inputs.

The random holdout included only 37 pairs in which both partners were absent from training. How well can the model rank candidate substrates for a previously uncharacterized enzyme? Testing that use would require measuring several substrates for each held-out enzyme under common assay conditions.

## Data and code availability

The Enz2Prop repository at https://github.com/NeurosnapInc/Enz2Prop provides the source code for training, validation, and inference, along with the training configurations and aggregate benchmark results.

A public web server for running Enz2Prop is available through the Neurosnap platform at https://neurosnap.ai/service/Enz2Prop.

We used CatLog snapshot 41cfd3114b, dated 30 October 2026 (Chowdhury Lab, 2026; Sajeevan et al., 2026). The CatLog database provides the measurements and their source-specific reuse terms. Section 2 describes how we curated and split the measurements.

## Author contributions

Both authors conceived and supervised the study. They developed and trained Enz2Prop, designed and ran the experiments, and wrote the manuscript.

## Competing interests

Both authors are affiliated with Neurosnap Inc., where K.A. is CEO. The company will benefit financially from developing and validating Enz2Prop for use in its bioinformatics services.

## Supplementary Information

### Curation and cohort sizes

**Table S1:** Measurements retained during curation. The 51,706 records that passed the input and length filters could each contribute measurements to more than one endpoint. Retained measurements were pooled by enzyme sequence and substrate to give the labeled pairs in the last column.

| Endpoint | Before review | Excluded | Retained | Labeled pairs |
|---|---|---|---|---|
| *K<sub>m</sub>* | 47,213 | 3,432 | 43,781 | 35,132 |
| *k*<sub>cat</sub> | 37,776 | 2,852 | 34,924 | 28,574 |
| Measured *k*<sub>cat</sub>/*K<sub>m</sub>* | 33,410 | 2,715 | 30,695 | 25,931 |

**Table S2:** Unique enzyme–substrate pairs and observed kinetic targets. The four OOD cohorts are subsets of the random test partition.

| Partition or cohort | Pairs | *K<sub>m</sub>* | *k*<sub>cat</sub> | *k*<sub>cat</sub>/*K<sub>m</sub>* |
|---|---|---|---|---|
| Training | 30,176 | 28,463 | 23,163 | 21,004 |
| Validation | 3,353 | 3,167 | 2,571 | 2,347 |
| Random test | 3,726 | 3,502 | 2,840 | 2,580 |
| Total | 37,255 | 35,132 | 28,574 | 25,931 |
| OOD40 | 79 | 77 | 54 | 35 |
| OOD60 | 114 | 112 | 84 | 60 |
| OOD80 | 144 | 138 | 101 | 76 |
| OOD99 | 169 | 161 | 119 | 89 |

### Benchmark results by cohort

**Table S3:** Mean absolute error in log_10_ units for the enzyme-cluster holdouts in Figure 4. For each endpoint and cohort, all methods use the same labeled pairs (*n*). Multipliers give the number of fitted models per prediction.

| Model | OOD40 | OOD60 | OOD80 | OOD99 |
|---|---|---|---|---|
| *K<sub>m</sub>* |  |  |  |  |
| Pairs (*n*) | 77 | 112 | 138 | 161 |
| Enz2Prop ×3 | 0.711 | 0.685 | 0.669 | 0.643 |
| UniKP ×1 | 0.752 | 0.712 | 0.708 | 0.667 |
| CataPro ×10 | 0.772 | 0.772 | 0.759 | 0.722 |
| OmniESI ×10 | 0.738 | 0.689 | 0.654 | 0.630 |
| CatPred ×10 | 0.749 | 0.697 | 0.660 | 0.633 |
| *k*<sub>cat</sub> |  |  |  |  |
| Pairs (*n*) | 54 | 84 | 101 | 119 |
| Enz2Prop ×3 | 1.083 | 0.935 | 0.903 | 0.950 |
| UniKP ×1 | 1.150 | 1.039 | 0.993 | 1.005 |
| CataPro ×10 | 1.123 | 1.053 | 1.008 | 1.044 |
| OmniESI ×10 | 1.112 | 0.980 | 0.945 | 0.985 |
| DLKcat ×1 | 1.141 | 1.001 | 0.975 | 1.022 |
| CatPred ×10 | 1.139 | 1.012 | 0.974 | 1.002 |
| Measured *k*<sub>cat</sub>/*K<sub>m</sub>* |  |  |  |  |
| Pairs (*n*) | 35 | 60 | 76 | 89 |
| Enz2Prop ×3 | 1.087 | 0.981 | 0.947 | 0.990 |
| UniKP ×1 | 1.203 | 1.080 | 1.046 | 1.057 |
| CataPro ×10 | 1.270 | 1.188 | 1.132 | 1.147 |

**Table S4:** Mean absolute error in log_10_ units for the training median and ridge regression controls. Sequence ridge uses positional one-hot features. Sequence + substrate ridge adds a Morgan fingerprint. The number of labeled pairs (*n*) applies to all three predictors.

| Predictor | Validation | Random test | OOD40 | OOD60 | OOD80 | OOD99 |
|---|---|---|---|---|---|---|
| *K<sub>m</sub>* |  |  |  |  |  |  |
| Pairs (*n*) | 3,167 | 3,502 | 77 | 112 | 138 | 161 |
| Training median | 1.007 | 1.013 | 0.908 | 0.890 | 0.959 | 0.974 |
| Sequence ridge | 0.678 | 0.695 | 1.121 | 1.066 | 1.062 | 1.018 |
| Sequence + substrate ridge | 0.583 | 0.607 | 0.976 | 0.972 | 0.931 | 0.899 |
| *k*<sub>cat</sub> |  |  |  |  |  |  |
| Pairs (*n*) | 2,571 | 2,840 | 54 | 84 | 101 | 119 |
| Training median | 1.186 | 1.160 | 1.257 | 1.191 | 1.214 | 1.250 |
| Sequence ridge | 0.694 | 0.712 | 2.107 | 1.894 | 1.790 | 1.729 |
| Sequence + substrate ridge | 0.684 | 0.691 | 1.397 | 1.277 | 1.229 | 1.217 |
| Measured *k*<sub>cat</sub>/*K<sub>m</sub>* |  |  |  |  |  |  |
| Pairs (*n*) | 2,347 | 2,580 | 35 | 60 | 76 | 89 |
| Training median | 1.396 | 1.402 | 1.268 | 1.255 | 1.293 | 1.299 |
| Sequence ridge | 0.976 | 1.013 | 1.494 | 1.387 | 1.378 | 1.350 |
| Sequence + substrate ridge | 0.900 | 0.956 | 2.305 | 2.342 | 2.168 | 2.076 |

## Notes

https://github.com/NeurosnapInc/Enz2Prop

https://neurosnap.ai/service/Enz2Prop

